# Distinct levels of chloroplast ppGpp differentially affect photosynthesis, metabolism and biomass in Arabidopsis

**DOI:** 10.64898/2026.12.14.773801

**Authors:** Takanari Nemoto, Kazuma Sakoda, Yuto Omata, Ryosuke Sasaki, Mikiko Kojima, Hitoshi Sakakibara, Akira Oikawa, Sousuke Imamura, Shinji Masuda

## Abstract

The chloroplast alarmone guanosine 5′-diphosphate 3′-diphosphate (ppGpp) regulates plastid gene expression, photosynthesis and plant growth, but how different levels of ppGpp affect plant physiology remains poorly understood. Here, we generated two *Arabidopsis thaliana* lines (OX1 and OX2) overexpressing *RSH3*, encoding a chloroplast ppGpp synthetase, in an *rsh1-rsh2-rsh3* background lacking major ppGpp hydrolase activity. OX1 showed strong *RSH3* expression and substantial ppGpp accumulation, accompanied by a pale-green phenotype, reduced photosystem II efficiency and enhanced non-photochemical quenching. By contrast, OX2 showed more moderate *RSH3* expression and ppGpp accumulation, maintained near-wild-type photosynthetic performance and exhibited increased biomass. Transcriptome and metabolome profiling revealed both shared and distinct responses between the two lines. Both accumulated polyamine-related metabolites and exhibited hypoxia-related transcriptional signatures, whereas the identities of differentially expressed genes and several metabolic responses differed markedly. Notably, OX2 preferentially accumulated S-methylmethionine and showed higher S-adenosylmethionine abundance than OX1. Exogenous S-methylmethionine affected plant growth and chlorophyll *a* content, supporting a possible contribution of altered SMM metabolism to the physiological phenotype of OX2, although SMM supplementation did not reproduce its enhanced-biomass phenotype. Together, these findings demonstrate that different states of *RSH3* overexpression and chloroplast ppGpp homeostasis are associated with distinct transcriptional, metabolic and photosynthetic outcomes rather than simply graded physiological responses. Our results suggest that controlled modulation of chloroplast ppGpp homeostasis may provide a means to alter plant metabolism and biomass while avoiding severe impairment of photosynthetic performance.

## Introduction

Increasing plant biomass and crop productivity is an important goal for meeting the growing global demand for food, feed, renewable materials, and bioenergy. The Green Revolution substantially increased the yields of major crops through genetic improvement, particularly by increasing the harvest index, together with increased inputs of fertilizers and other agricultural resources (Pingali, 2012). However, the potential for further increases in harvest index is limited, and increasing total biomass production has therefore become an important target for achieving further gains in crop productivity.

Because photosynthesis ultimately determines the conversion of solar energy into organic carbon, improving photosynthetic efficiency has been proposed as one of the most promising strategies for increasing plant biomass, and considerable efforts have consequently been directed toward improving different components of photosynthesis, including Rubisco activity, regeneration of ribulose-1,5-bisphosphate, photosynthetic electron transport, photoprotection, photorespiration, and CO₂ concentration around Rubisco (Long et al., 2015; Zhu et al., 2010). Importantly, several studies have demonstrated that genetic manipulation of photosynthetic processes can indeed increase plant biomass. For example, accelerating the relaxation of non-photochemical quenching following transitions from high to low irradiance increased photosynthetic carbon assimilation and dry matter production by approximately 15% in tobacco grown under field conditions (Kromdijk et al., 2016). Likewise, engineering Rubisco and alternative photorespiratory pathways increased photosynthetic efficiency and biomass production in Arabidopsis and tobacco under laboratory conditions (South et al., 2019; Yamori et al., 2026). These findings provide proof of concept that manipulation of photosynthetic processes can enhance plant productivity.

However, plant biomass production is not determined solely by the instantaneous capacity for photosynthetic carbon assimilation, but depends on the coordinated balance between carbon acquisition and its utilization by growing sink tissues (Rosado-Souza et al., 2023; White et al., 2016). The coordination is particularly important under nutrient-limited conditions, because the photosynthetic apparatus represents a major investment of cellular resources, especially nitrogen (Hikosaka & Terashima, 1995). Maintaining photosynthetic capacity in excess of metabolic demand may therefore be energetically and nutritionally costly and can also increase the risk of excessive production of reactive oxygen species (Foyer & Noctor, 2005). Thus, regulatory mechanisms that dynamically adjust photosynthetic activity to cellular nutrient and metabolic status may be important determinants of plant growth and biomass production.

One regulatory system that may contribute to such coordination is mediated by the hyperphosphorylated guanine nucleotide guanosine 5′-diphosphate 3′-diphosphate (ppGpp). In bacteria, ppGpp is a central regulator of the stringent response and coordinates cellular metabolism and growth with nutrient availability (Potrykus & Cashel, 2008). Plants have retained this ancient bacterial regulatory system in chloroplasts, where ppGpp synthesis and degradation are controlled by nuclear-encoded RelA/SpoT homolog (RSH) proteins (Boniecka et al., 2017; Maekawa et al., 2015; Masuda et al., 2008; Mehrez et al., 2023; Mizusawa et al., 2008; Ono et al., 2021; Sugliani et al., 2016; Tozawa et al., 2007). Perturbation of RSH activity or artificial accumulation of ppGpp strongly affects chloroplast gene expression, photosynthetic activity, and chloroplast development (Crespo et al., 2025; Maekawa et al., 2015; Mehrez et al., 2023; Nomura et al., 2012; Ono et al., 2021; Romand et al., 2022; Sato et al., 2009; Sugliani et al., 2016). These observations have established ppGpp as an important regulator linking chloroplast gene expression and photosynthetic activity to environmental and physiological conditions.

Intriguingly, modulation of ppGpp metabolism can have both positive and negative effects on plant biomass production. An *RSH3*-overexpressing line with moderate constitutive ppGpp accumulation showed enhanced shoot growth, particularly under nutrient-limiting conditions, and subsequent work linked its increased fresh weight under low-nitrogen conditions to altered amino acid and protein homeostasis (Goto et al., 2022; Maekawa et al., 2015). In contrast, other *RSH2*- or *RSH3*-overexpressing lines, as well as plants conditionally induced to accumulate high levels of ppGpp, were small and pale or exhibited reduced fresh weight, indicating that excessive or sustained ppGpp accumulation can inhibit plant growth (Goto et al., 2024b; Sugliani et al., 2016). Moreover, in soil-grown plants, the ppGpp-accumulating line exhibited increased fresh weight under low-nitrogen conditions, although they reduced growth upon sustained induction on agar medium (Goto et al., 2024a; Goto et al., 2024b). Collectively, these findings indicate that the effects of ppGpp on plant biomass depend not only on its abundance but also on the duration of its accumulation, nutrient availability, and growth conditions. However, the metabolic mechanisms underlying these context-dependent effects remain poorly understood.

Here, we investigated how distinct steady-state levels of ppGpp influence cellular responses using two *RSH3*-overexpressing lines (OX1 and OX2) newly generated in an *rsh* triple-mutant background lacking all ppGpp hydrolase activity (*rsh1-rsh2-rsh3*). By integrating phenotypic, transcriptomic, and metabolomic analyses, we examined how quantitative differences in ppGpp accumulation affect nuclear and organellar gene expression, primary metabolism, and phytohormone homeostasis. Although elevated ppGpp levels elicited broadly shared functional responses, the two lines exhibited distinct patterns of transcriptional and metabolic reprogramming. In particular, our analyses identified S-methylmethionine (SMM) as a metabolite associated with the higher-ppGpp state and revealed a potential link between SMM accumulation and chlorophyll content. Together, our findings suggest that the plant stringent response comprises a core set of responses that is activated when ppGpp levels rise above basal levels, as well as additional responses that depend on the amount of ppGpp and affect metabolism and plant physiology.

## Result

### Effects of different ppGpp accumulation levels on plant phenotypes and biomass

In this study, to clarify the relationship between ppGpp levels and phenotypes, we sought to generate new *RSH3*-overexpressing lines with different levels of ppGpp accumulation. The previously generated *RSH3*-overexpressing lines were established in the *rsh2-rsh3* double-mutant background (Maekawa et al., 2015; Sugliani et al., 2016). In this genetic background, accumulated ppGpp could potentially be degraded by the remaining RSH1 hydrolase, and therefore ppGpp accumulation was expected to be restricted to a certain range or to be unstable. Therefore, in this study, we generated new *RSH3*-overexpressing lines with distinct and stable levels of ppGpp accumulation by expressing *RSH3* in the *rsh1-rsh2-rsh3* triple-mutant background, and two independent lines, OX1 and OX2, could be isolated.

Transcript levels of *RSH3* were approximately 16-fold (Log_2_ fold change = 4.22) and 2.7-fold (Log_2_ fold change = 1.47) higher in OX1 and OX2, respectively, than wild-type (WT) (Supplemental Table S1). Consistent with these differences in *RSH3* expression, ppGpp accumulation was significantly elevated in OX1 and showed a modest, although non-significant, increase in OX2 relative to WT (Fig. 1a), suggesting that higher *RSH3* expression tends to be associated with higher ppGpp accumulation. The pale-green phenotype previously reported for *RSH3* overexpression lines (Maekawa et al., 2015; Sugliani et al., 2016) was also observed in OX1, whereas OX2 exhibited leaf coloration comparable to that of WT (Fig. 1b). Fresh weight was significantly higher in OX2 than in WT (Fig. 1c). Dry weight was significantly higher in both OX1 and OX2 than in WT, with OX2 showing the greatest increase among the genotypes examined (Fig. 1d). When grown in soil, OX1 and OX2 plants were smaller and larger, respectively, than WT plants (Fig. 1e). Consistent with these phenotypic differences, dry weight was significantly lower in OX1 and higher in OX2 than in WT (Fig. 1f). Taken together, these results indicate that the effects of ppGpp accumulation on plant growth and biomass are not simply proportional to its accumulation level, although elevated ppGpp accumulation is associated with the pale-green phenotype. These contrasting phenotypic responses prompted us to examine how different levels of ppGpp accumulation affect gene expression and cellular metabolism.

**Fig. 1.**
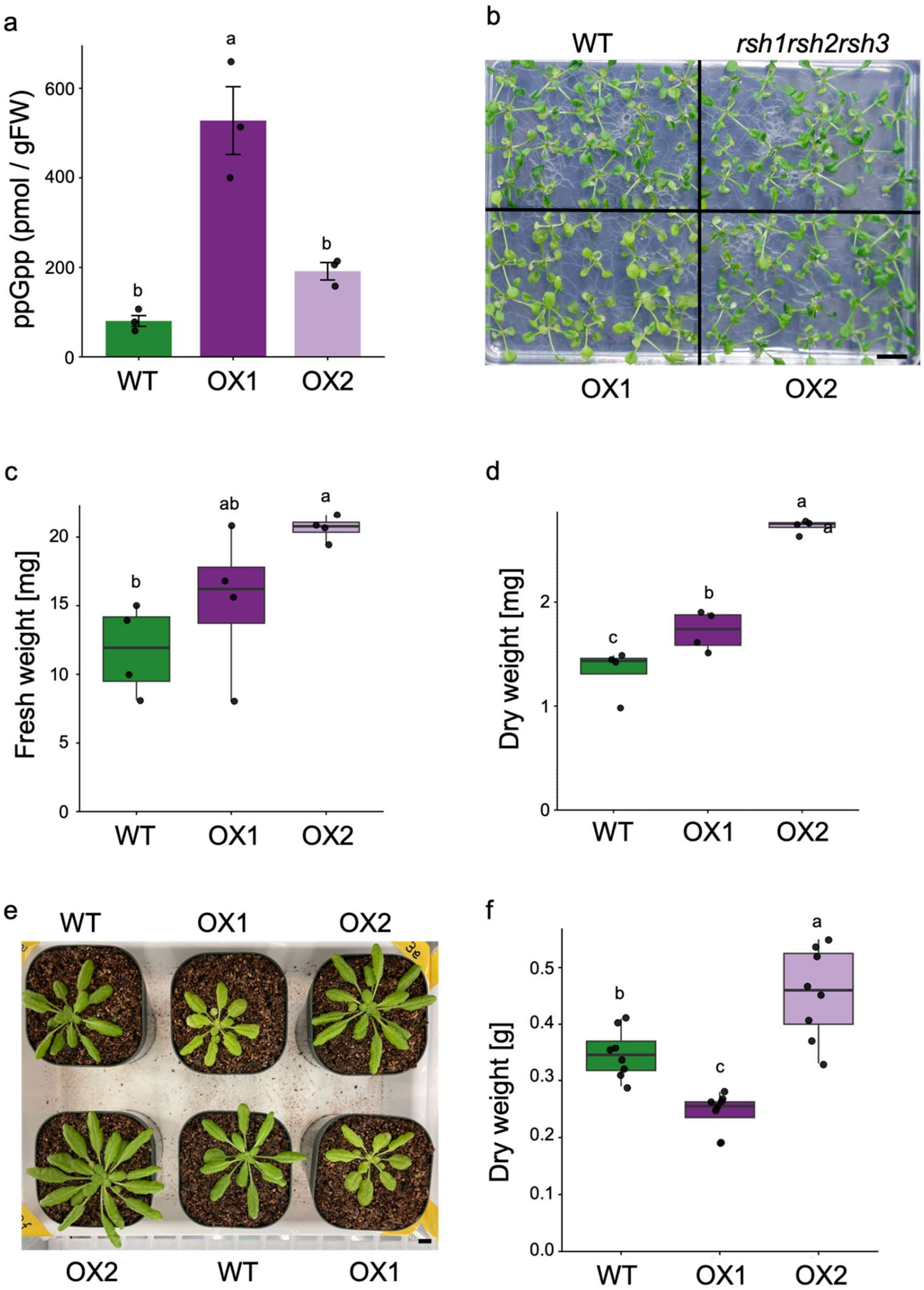
Phenotypes and ppGpp accumulation in *RSH3* OX lines. (a) Representative image of seedlings grown on ½ MS medium supplemented with 1% sucrose for 14 days under continuous light. (b) ppGpp levels in the shoot tissues of plants grown under the same condition as in (a). bar = 1 cm (c, d) Fresh weight and dry weight of plants grown under the conditions described in (a) (e) Representative image of plants grown in soil at 40 days after the sowing. Scale bar = 1 cm. (f) Dry weight of the above ground biomass of plants grown under the conditions described in (e). Different letters indicate significant differences among genotypes (Tukey–Kramer test, *P* < 0.05).

### Effects of different ppGpp accumulation on transcription of nuclear-encoded genes

To elucidate how differences in ppGpp accumulation affect downstream signaling pathways, we performed transcriptome analyses of OX1 and OX2 and compared their gene expression profiles with that of WT. Previous studies have shown that ppGpp affects the expression of a wide range of genes, including both plastid-encoded and nuclear-encoded genes (Aballay et al., 2026; Maekawa et al., 2015; Nemoto et al., 2026; Romand et al., 2022; Sugliani et al., 2016). Based on these findings, we hypothesized that differences in ppGpp accumulation would results in distinct transcriptional profiles. In particular, we expected OX1, which accumulates higher levels of ppGpp, to exhibit more pronounced transcriptional changes than OX2. Transcriptome analysis identified 188 upregulated and 199 downregulated genes in OX1 relative to WT (Fig. 2a). In contrast, 414 genes were upregulated and 302 genes were downregulated in OX2 (Fig. 2b). Thus, unexpectedly, a greater number of differentially expressed genes (DEGs) was detected in OX2 than in OX1, despite the lower level of ppGpp accumulation in OX2 (Fig. 1a).

**Fig. 2.**
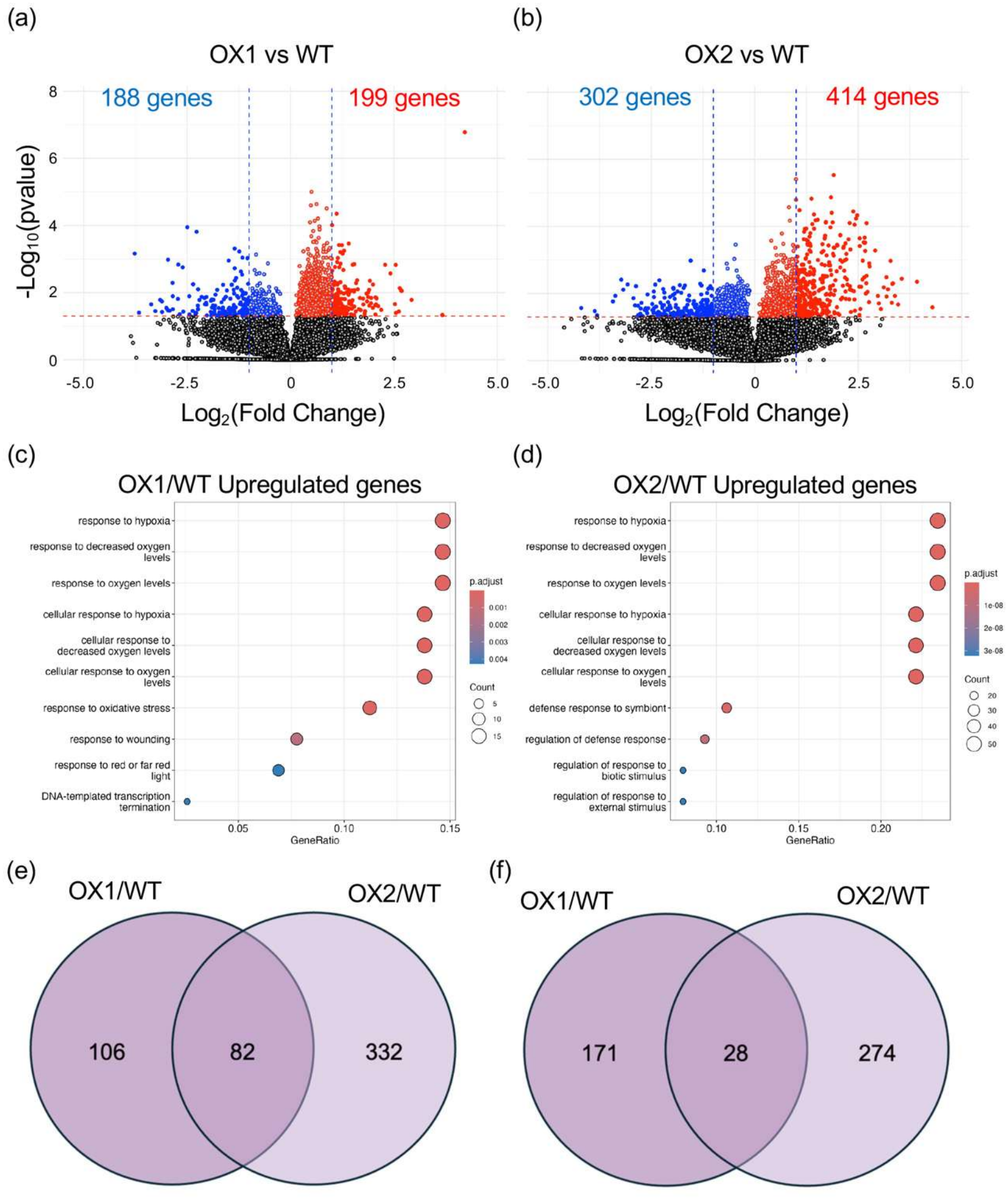
RNA-seq analysis of transcriptomic changes in *RSH3* overexpression lines. Seedlings were grown on ½ MS medium supplemented with 1% sucrose under continuous light for 14 days and used for RNA-seq analysis. (a, b) Volcano plots showing differential gene expression in OX1 (a) and OX2 (b) compared with WT. The x-axis represents log₂ (Fold change) calculated as the ratio of transcript per million (TPM) in OX1 or OX2 relative to WT, and the y-axis represents −log₁₀(pvalue). Red and blue circles indicate upregulated and downregulated genes, respectively. Filled circles denote genes with p values < 0.05. Differentially expressed genes were defined using a log₂(Fold change) of > 1 or < −1.(c, d) GO enrichment analysis of genes upregulated in OX1 (c) and OX2 (d). Enriched GO terms were identified based on significantly upregulated genes in each genotype. (e, f) Venn diagram showing the overlap of (e) upregulated genes and (f) downregulated genes between OX1 and OX2. The numbers indicate the total count of genes uniquely or commonly upregulated in each line.

Gene Ontology (GO) enrichment analysis of the upregulated genes revealed significant enrichment of hypoxia-related GO terms in both OX1 and OX2 (Fig. 2c, d). Although induction of hypoxia-related responses by chloroplast ppGpp accumulation has not been reported previously, this enrichment was consistently observed in both lines. In contrast, GO analysis of the downregulated genes revealed enrichment of pathogen- and stress-related terms, with responses to oomycete pathogens enriched in OX1 and jasmonic acid-related responses enriched in OX2 (Supplemental Fig. S1a, b). Genes involved in pigment biosynthesis, including flavonoid, anthocyanin, and chlorophyll biosynthesis, were commonly downregulated in both lines. Overall, despite some genotype-specific differences, DEGs on OX1 and OX2 showed broadly similar functional profiles at the GO-term level.

We next examined the overlap between DEGs in OX1 and OX2 to determine whether the genes underlying these broadly similar functional responses were shared between the two lines. Among the upregulated genes, 106 of 188 DEGs in OX1 and 332 of 414 DEGs in OX2 were unique to each line (Fig. 2e). Similarly, among the downregulated genes, 171 of 199 DEGs in OX1 and 274 of 302 DEGs in OX2 were unique to each line (Fig. 2f). Thus, despite the overall similarity in enriched GO categories, the identities of the genes responding to ppGpp accumulation differed substantially between OX1 and OX2.

GO enrichment analysis of these uniquely regulated genes further revealed genotype-specific response patterns (Fig. S1c–e). Among uniquely upregulated genes, OX1 showed significant enrichment of GO terms associated with red- and far-red-light responses and stress responses, whereas hypoxia-related GO terms were enriched among uniquely upregulated genes in OX2 (Supplemental Fig. S1c, d). Among uniquely downregulated genes, OX1 exhibited enrichment of stress- and pathogen-related GO terms, including responses to oomycetes, whereas no significantly enriched GO terms were detected in OX2 (Supplemental Fig. S1e). Together, these results indicate that although OX1 and OX2 exhibit broadly similar functional responses at the GO-term level, quantitative differences in ppGpp accumulation substantially affect the identities of the genes underlying these responses. In particular, high ppGpp accumulation in OX1 was associated with the induction of a broader range of stress-related responses, whereas OX2 exhibited a distinct hypoxia-related transcriptional response.

Previous studies have demonstrated that ppGpp directly inhibits the activity of the plastid-encoded RNA polymerase (PEP), which primarily transcribes photosynthesis-related genes in chloroplasts (Sato et al., 2009). In addition, ppGpp accumulation has been suggested to affect the expression of genes transcribed by the nuclear-encoded plastid RNA polymerase (NEP) (Maekawa et al., 2015; Sugliani et al., 2016). To examine the effects of different levels of ppGpp accumulation on plastid gene expression, we compared the transcript levels of chloroplast-encoded genes in OX1 and OX2. RNA-seq analysis revealed that in OX1, which accumulates high levels of ppGpp, transcript levels of photosynthesis-related genes, including *psbK*, *psbI*, *atpI*, *ycf4*, and *ccsA*, were reduced (Supplemental Fig. S2a). In contrast, genes involved in transcription and translation, including *rpoC2* and several *rpl* and *rps* genes, showed increased transcript levels, whereas that of *clpP*, encoding a chloroplast protease subunit, was reduced (Supplemental Fig. S2a). In OX2, changes in plastid gene expression were less pronounced, although increased transcript levels of *psbM* and *psbN* and decreased transcript levels of *petA* were observed (Supplemental Fig. S2b).

### Different levels of ppGpp accumulation alter metabolite profiles

In plants, intracellular metabolite levels are closely associated with biomass production (Okazaki & Saito, 2011). To examine how differences in ppGpp accumulation affect metabolic profiles, we performed metabolome analysis using plants grown under the same conditions as those used for RNA-seq analysis. Compared with WT, 14 metabolites in OX1 and 9 metabolites in OX2 were significantly increased (Fig. 3a), whereas 3 metabolites in OX1 and 4 metabolites in OX2 were significantly decreased (Fig. 3b).

**Fig. 3.**
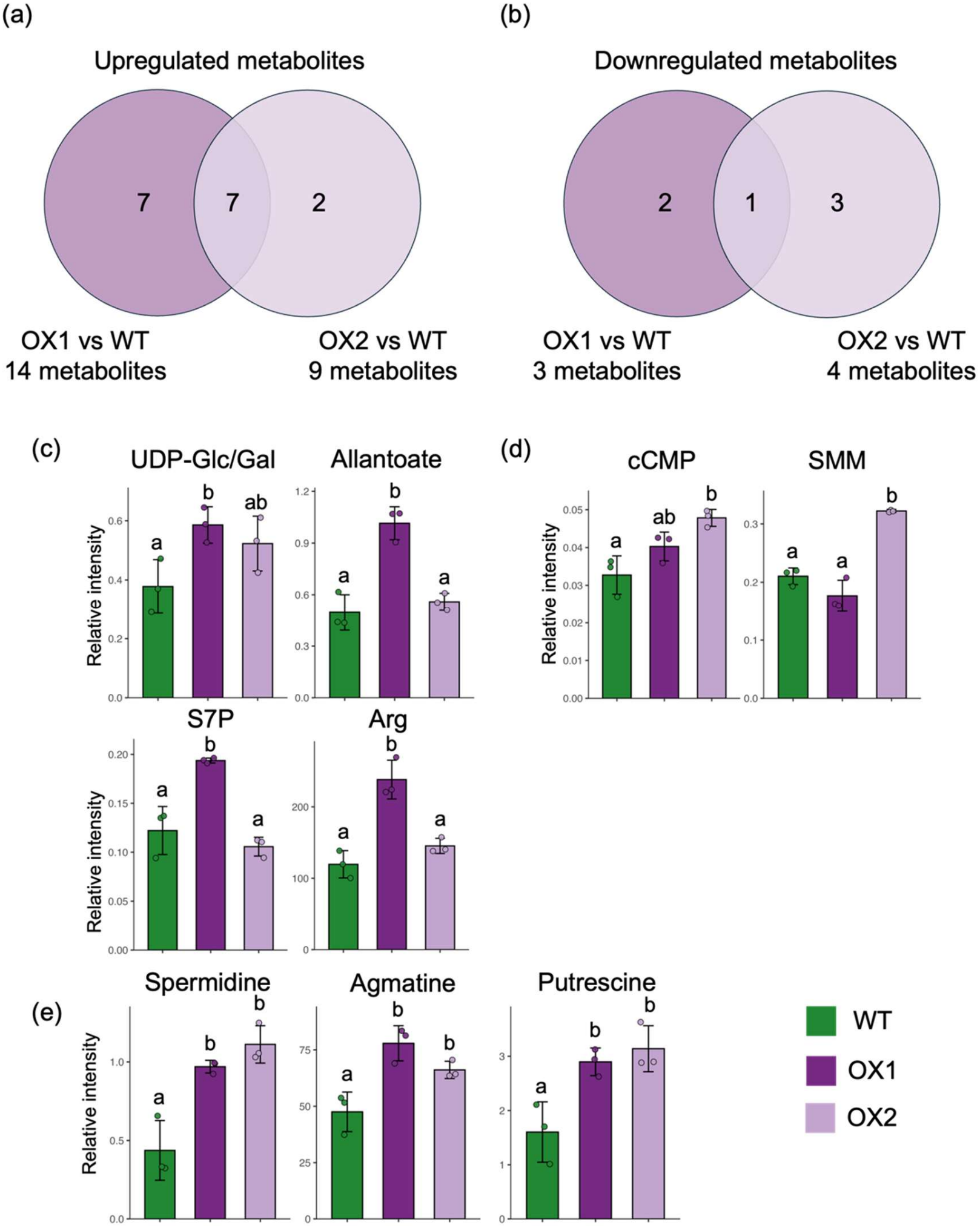
Changes in metabolite accumulation in *RSH3* overexpression lines. (A, B) Venn diagrams showing metabolites that were significantly increased (A) or decreased (B) in OX1 and OX2 compared with WT. (C) Representative metabolites that accumulated specifically in OX1, including sedoheptulose-7-phosphate (S7P), arginine (Arg), UDP-glucose, and allantoate. (D) Representative metabolites that accumulated specifically in OX2, including 3′,5′-cyclic cytidine monophosphate (cCMP) and S-methylmethionine (SMM). (E) Polyamines commonly increased in both OX1 and OX2, including spermidine, agmatine, and putrescine. Metabolite levels were determined by metabolome analysis using plants grown under the same conditions as those used for RNA-seq analysis. Bars represent mean ± SD (n = 3). Different letters indicate significant differences among genotypes (Tukey–Kramer test, *P* < 0.05).

Among the metabolites specifically increased in OX1 was sedoheptulose 7-phosphate (S7P), an intermediate of the Calvin-Benson cycle (Fig. 3c) (Bauwe et al., 2010). Arg also accumulated to high levels in OX1 (Fig. 3c). In addition, the levels of UDP-glucose and UDP-galactose were increased in OX1 (Fig. 3c). These sugar nucleotides are involved in cell wall polysaccharide biosynthesis and glycan modification, and UDP-galactose also serves as a sugar donor for the synthesis of monogalactosyldiacylglycerol (MGDG) (Christopher & Ende, 2018; Joyard et al., 1998). Allantoate, a nitrogen-related metabolite derived from purine catabolism and involved in nitrogen remobilization, also accumulated in OX1 (Fig. 3c, Werner et al., 2008).

In contrast, OX2 showed increased levels of 3′,5′-cyclic cytidine monophosphate (cCMP) and SMM compared with both WT and OX1 (Fig. 3d). cCMP is a cyclic nucleotide that functions as a second messenger in bacteria (Tal et al., 2021), whereas SMM is a sulfur-containing metabolite associated with S-adenosylmethionine (SAM) metabolism and is implicated in the transport and storage of sulfur and methyl groups in plants (Watanabe et al., 2021).

Metabolites commonly increased in both OX1 and OX2 included the polyamines spermidine (Spd), agmatine (Agm), and putrescine (Put) (Fig. 3e), as well as the amino acids Lys and Asn (Supplemental Table S2). Polyamines play important roles in plant growth, stress tolerance, and metabolic acclimation (Blázquez, 2024; Chen et al., 2019; Sheng et al., 2022). The accumulation of these metabolites in both overexpression lines suggests that enhanced polyamine metabolism may represent a common metabolic response to elevated chloroplast ppGpp levels.

Because phytohormones play important roles in regulating plant growth, development, and stress responses (Eckardt, 2015; Gray, 2004; Vanstraelen & Benkov, 2012), we next examined whether phytohormone levels differed among the genotypes. Transcriptome analysis revealed differential expression between OX1 and OX2 of genes associated with phytohormone responses, including the cytokinin (CK)-responsive gene *ARR4* and the ABA-responsive gene *LTI78* (Supplementary Fig. S3a). Moreover, GO enrichment analysis indicated altered expression of stress-responsive genes in both OX1 and OX2 (Fig. 2c, d; Supplementary Fig. S1c, d). We therefore quantified endogenous phytohormone levels in WT, OX1, and OX2.

Among the CK species examined, cis-zeatin riboside (cZR) and isopentenyladenosine riboside (iPR) levels were significantly lower in OX1 than in WT and OX2 (Supplementary Fig. S3b; Supplemental Table S3). In contrast, *N^6^*-(Δ^2^-isopentenyl)adenine (iP) levels were reduced in OX2 compared with WT and OX1. No significant differences were observed in other CK species or in indole-3-acetic acid (IAA), a major auxin involved in plant growth regulation (Supplementary Fig. S3b; Supplemental Table S3). Similarly, levels of ABA and other stress-related phytohormones, including JA and SA, did not differ significantly among the genotypes (Supplementary Fig. S3b; Supplemental Table S3). Ethylene, which is known to accumulate under hypoxic conditions, could not be quantified using the phytohormone profiling method employed in this study. These results suggest that different levels of ppGpp accumulation induce distinct metabolic states, which may contribute to the differential effects of ppGpp on plant biomass.

### Exogenous SMM specifically increases chlorophyll *a* content

Metabolome analysis revealed that SMM accumulated to higher levels in OX2 than in both WT and OX1 plants (Fig. 2d). As described above, SMM can contribute to SAM synthesis through the SMM cycle (Watanabe et al., 2021). We therefore compared SAM levels between OX1 and OX2. SAM levels were lower in OX1 than in OX2, corresponding to approximately 65% of those in OX2 (Fig. 4a). SAM is a precursor for polyamine biosynthesis, in which SAM decarboxylase (SAMDC) catalyzes the production of decarboxylated SAM (Marco et al., 2014). Because polyamine levels were elevated in both OX1 and OX2 (Fig. 3e), we next examined *SAMDC* expression. Transcript analysis revealed comparable *SAMDC* expression levels between OX1 and OX2 (Fig. 4b), suggesting that the difference in SAM abundance is unlikely to result from transcriptional regulation of *SAMDC*. We also examined the expression of *SAM1*, which encodes S-adenosylmethionine synthetase. However, *SAM1* transcript levels were similar between OX1 and OX2 (log₂ fold change: 6.84 ± 0.23 in OX1 and 6.81 ± 0.40 in OX2). Thus, the higher SAM level in OX2 cannot be readily explained by differences in the expression of either *SAMDC* or *SAM1*.

**Fig. 4.**
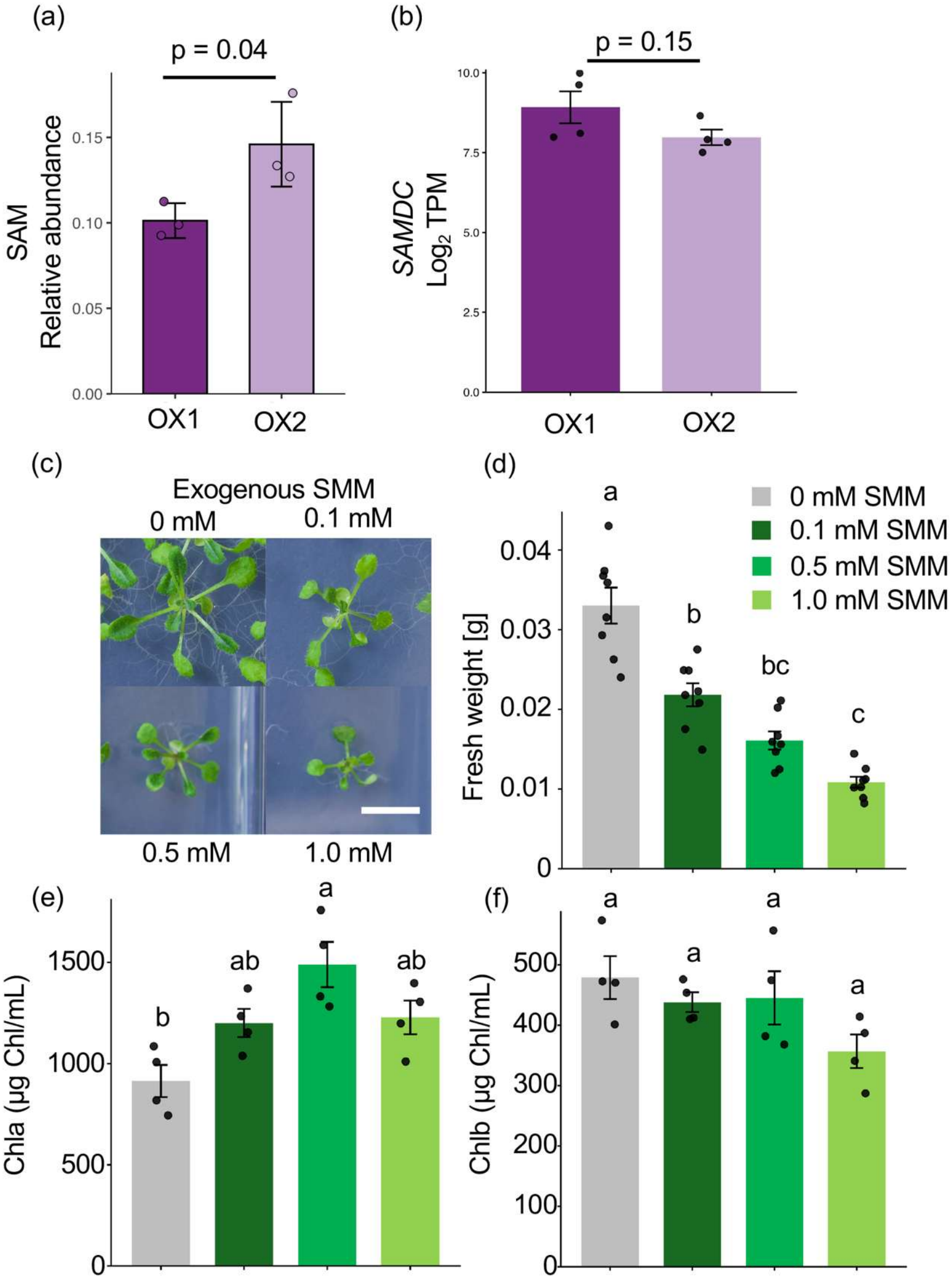
SAM abundance and effects of exogenous SMM on seedling growth and chlorophyll content. (a) Relative abundance of S-adenosylmethionine (SAM) in OX1 and OX2 determined by metabolome analysis. (b) Transcript abundance of S-adenosylmethionine decarboxylase (SAMDC) in OX1 and OX2, expressed as log₂-transformed transcripts per million (TPM) based on RNA-seq data. P values in (a) and (b) were calculated using Welch’s t-test. For the SMM treatment experiments (c–f), WT seedlings were grown on ½ MS medium without sucrose under continuous light for 18 days. (c) Representative images of WT seedlings grown on ½ MS medium supplemented with 0, 0.1, 0.5, or 1.0 mM SMM. Scale bar, 1.0 cm. (d) Fresh weight and (e, f) chlorophyll a (e) and chlorophyll b (f) contents of WT seedlings grown at the indicated SMM concentrations. Bars represent means ± SD, and individual dots represent biological replicates [(a), n = 3; (b), n = 4; (d), n = 8; (e, f), n = 4]. Different letters indicate significant differences among treatments (Tukey–Kramer test, *P* < 0.05).

Previous studies have shown that overexpression of an SMM transporter increases SMM accumulation in leaves and phloem and is accompanied by enhanced biomass production (Tan et al., 2010) , suggesting a possible link between SMM accumulation and plant growth. To examine whether increased SMM accumulation could contribute to the enhanced biomass of OX2, we grew WT plants on medium supplemented with different concentrations of SMM. Unexpectedly, plant growth was inhibited by SMM supplementation in a concentration-dependent manner (Fig. 4c). Shoot fresh weight measured after 18 days of growth was significantly reduced by the addition of 0.1 mM SMM, and this reduction was even more pronounced at 1.0 mM SMM. (Fig. 4d). In contrast, chlorophyll *a* (Chl *a*) content increased in a concentration-dependent manner and was significantly higher in plants treated with 0.5 mM SMM than in untreated plants (Fig. 4e). Chlorophyll *b* (Chl *b*) content, however, was not significantly affected by SMM treatment (Fig. 4f). These results indicate that exogenous SMM promotes Chl *a* accumulation but is insufficient on its own to account for the enhanced biomass observed in OX2.

### Different levels of ppGpp accumulation differentially affect photosynthetic performance

Previous studies have shown that overexpression of *RSH3* increases chloroplast ppGpp levels and induces non-photochemical quenching (NPQ) (Honoki et al., 2018; Romand et al., 2025). In addition, *RSH3*-overexpressing plants exhibit reduced accumulation of photosynthesis-related proteins, particularly components of photosystem II (PSII) and the photosynthetic electron transport chain (Maekawa et al., 2015; Sugliani et al., 2016). Given these observations, together with the increase in Chl *a* content induced by SMM treatment (Fig. 4e), we examined whether the different levels of ppGpp accumulation in OX1 and OX2 differentially affect photosynthetic performance.

We performed pulse-amplitude-modulated (PAM) chlorophyll fluorescence measurements using plants grown under standard conditions. The maximum quantum yield of PSII (Fv/Fm) was significantly lower in OX1 than in WT and OX2, indicating reduced maximum PSII efficiency in dark-adapted OX1 plants (Fig. 5a). Consistently, the effective quantum yield of PSII [Y(II)] under illumination was also lower in OX1 than in WT and OX2 (Fig. 5b). In contrast, NPQ was higher in OX1 than in WT and OX2 throughout the measurement period (Fig. 5c), indicating enhanced regulated dissipation of excitation energy as heat. Y(NO), which reflects non-regulated energy dissipation, did not show a marked increase in OX1 (Fig. 5d). Together, these results indicate that although PSII photochemical efficiency is reduced in OX1, increased NPQ enhances regulated energy dissipation. In OX2, Fv/Fm, Y(II), NPQ, and Y(NO) were largely comparable to those in WT (Fig. 5), indicating that moderate ppGpp accumulation in OX2 does not substantially affect PSII photochemical performance or energy partitioning under the conditions examined. Consistent with the results in chlorophyll fluorescence measurement, gas exchange measurement reproduced the phenotypic difference: a CO_2_ assimilation rate per unit leaf are (*A*) was lower in OX1 under both low and high light conditions than in WT, whereas there was no substantial difference in *A* between WT and OX2 (Figs. 5e-g).

**Fig. 5.**
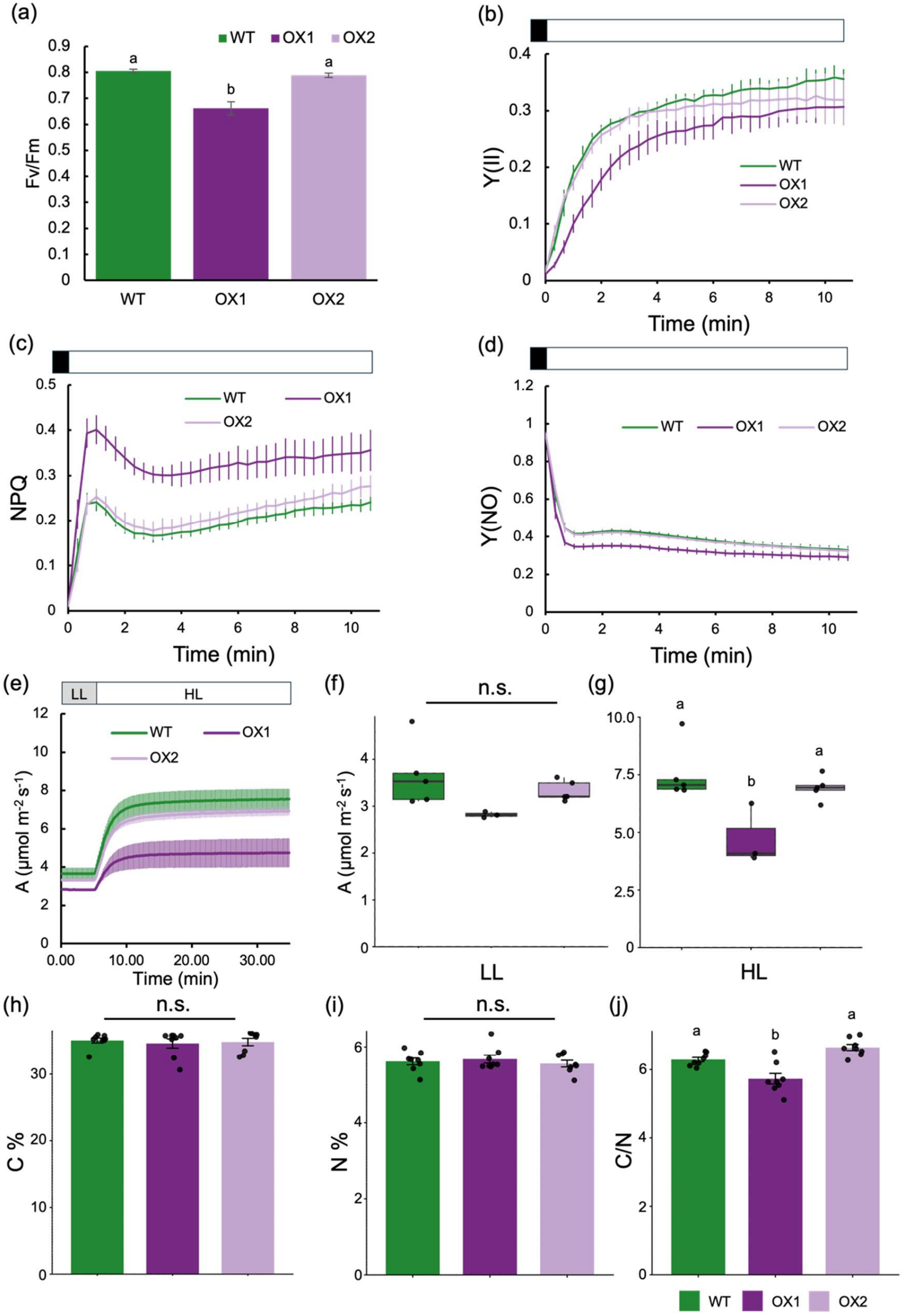
Photosynthetic performance of RSH3-overexpressing lines. (a) Maximum quantum yield of photosystem II (PSII; Fv/Fm) in WT, OX1, and OX2 plants after 30 min of dark adaptation. (b–d) Time courses of the effective quantum yield of PSII [Y(II)] (b), non-photochemical quenching (NPQ) (c), and the quantum yield of non-regulated energy dissipation [Y(NO)] (d). Chlorophyll fluorescence was measured in non-bleached leaves using pulse-amplitude-modulated fluorometry. After dark adaptation, leaves were exposed to actinic light at 55 μmol photons m⁻² s⁻¹. Black and white bars indicate darkness and actinic illumination, respectively. Values represent means ± SD from at least three independent biological replicates. (e–g) A CO₂ assimilation rate per unit leaf area (*A*_leaf_) under low light (LL; PPFD = 100 μmol photons m⁻² s⁻¹) and high light (HL; PPFD = 500 μmol photons m⁻² s⁻¹). (e) Time course of *A*_leaf_ after a transition from LL to HL. (f, g) steady-state *A*_leaf_ under LL and HL, respectively. (h–j) Carbon concentration (h), nitrogen concentration (i), and C/N ratio (j) of soil-grown plants harvested at 59 – 61 days after sowing. Different letters in figures indicate significant differences among genotypes (Tukey–Kramer test, P < 0.05).

Given the reduced photosynthetic performance of OX1, we hypothesized that carbon assimilation might be impaired, potentially altering the carbon-to-nitrogen (C/N) balance and resulting in the lower biomass in OX1 compared with OX2. To test this hypothesis, we quantified C and N concentrations in medium- and soil-grown plants. Under both culture conditions, there was no significant difference in C and N concentrations among WT, OX1, and OX2 (Figs. 5h, 5i, Supplemental Fig. S4). On the other hand, C/N was significantly lower in OX1 than WT and OX2 under soil-culture conditions (Figs. 5j), while there was no significant difference under medium-culture conditions (Supplemental Fig. S4).

## Discussion

### Different states of ppGpp accumulation are associated with distinct physiological outcomes

In this study, we investigated how different states of *RSH3* overexpression and chloroplast ppGpp accumulation affect plant physiology by comparing two *RSH3*-overexpressing lines with contrasting phenotypes. OX1, which showed strong *RSH3* expression (Supplemental Table S1) and substantial ppGpp accumulation (Fig. 1a), exhibited a pale-green phenotype (Fig. 1b), impaired PSII photochemical performance and CO_2_ assimilation rate, and enhanced NPQ (Fig. 5). In contrast, OX2, which showed a more moderate increase in *RSH3* expression and only a modest increase in ppGpp, maintained near-WT leaf coloration and photosynthetic performance while exhibiting the greatest biomass accumulation (Fig. 1c-f). Moreover, the two lines showed substantially different transcriptional and metabolic profiles despite sharing several responses (Figs 2, 3). These observations suggest that perturbation of chloroplast ppGpp homeostasis does not simply produce progressively stronger versions of the same phenotype but can be associated with distinct physiological states.

Previous studies have established that excessive ppGpp accumulation suppresses chloroplast function. Constitutive or inducible accumulation of ppGpp alters plastid gene expression, reduces the abundance of photosynthetic proteins, impairs photosynthetic activity, and affects plant growth (Maekawa et al., 2015; Romand et al., 2022; Sugliani et al., 2016). The phenotype of OX1 is largely consistent with these observations. OX1 showed reduced Fv/Fm, Y(II) and *A*_leaf_, together with increased NPQ (Fig. 5), indicating that reduced PSII photochemical efficiency accompanied by enhanced regulated thermal dissipation associated with the lower CO_2_ assimilation rate. The lowered Y(NO) in OX2 further suggests that excitation energy that could not be used for photochemistry was preferentially dissipated through regulated photoprotective processes rather than through non-regulated energy loss. Similar increases in NPQ have been observed previously in plants with elevated ppGpp levels (Honoki et al. 2018, 2018; Romand et al., 2022; Sugliani et al., 2016). Thus, strong accumulation of ppGpp appears to impair photosynthetic capacity while simultaneously enhancing mechanisms that dissipate excess excitation energy.

### *RSH3* overexpression induces shared and distinct transcriptional and metabolic responses

The transcriptome data further revealed that the downstream responses to *RSH3* overexpression were not simply related to the magnitude of ppGpp accumulation. Unexpectedly, more DEGs were detected in OX2 than in OX1 (Fig. 2), despite substantially stronger *RSH3* expression and ppGpp accumulation in OX1 (Fig. 1a). Moreover, only a limited fraction of DEGs was shared between the two lines. Thus, stronger *RSH3* expression did not simply amplify the transcriptional changes observed in OX2. Instead, OX1 and OX2 established substantially different nuclear transcriptional states. Despite these differences, hypoxia-related GO categories were enriched among upregulated genes in both lines (Fig. 2c, d). A core set of hypoxia-responsive genes in *Arabidopsis* includes transcription factors, signaling components, and enzymes involved in metabolic adaptation to reduced oxygen availability (Mustroph et al., 2009). Because oxygen status was not directly examined here, this response should be regarded as a hypoxia-like transcriptional signature rather than evidence of physiological hypoxia. Perturbation of chloroplast function can alter cellular energy, redox, and metabolic states, and such changes may activate signaling pathways that partially overlap with those induced by oxygen limitation. It will therefore be important to determine whether the hypoxia-like response reflects altered oxygen status or instead results from metabolic or chloroplast-derived retrograde signaling.

Metabolome analysis similarly revealed both shared and line-specific responses. A prominent common feature was the accumulation of the polyamine-related metabolites, such as putrescine, spermidine, and agmatine in both OX1 and OX2 (Fig. 3e). Polyamines participate in plant growth and stress acclimation, and their metabolism is closely connected to Arg and SAM metabolism (Ge et al., 2006; Urano et al., 2004; Liebsch et al., 2022). Their accumulation may therefore represent a common metabolic response to *RSH3* overexpression or altered chloroplast ppGpp homeostasis. However, because OX1 and OX2 exhibited markedly different photosynthetic and growth phenotypes (Figs 1, 5), polyamine accumulation alone is unlikely to determine these phenotypes. The metabolic profile of OX1 was additionally characterized by increased levels of several nitrogen-rich metabolites, including Arg, Asn, Lys, and allantoate (Supplemental Table S2). Their accumulation suggests redistribution of nitrogen among intracellular metabolite pools in OX1. In addition, C/N ratio of OX1 was significantly lower than that of WT and OX2 under soil-culture conditions, while it did not differ significantly under medium-culture conditions (Fig. 5, Supplemental Fig. S4), indicating that changes in individual metabolite pools would translate into altered whole-plant C/N composition depending on growth conditions. Previous studies have shown that the effects of ppGpp overaccumulation on carbon and nitrogen metabolism vary with nitrogen availability and growth conditions (Goto et al., 2022; Goto et al., 2024a). Thus, the metabolic changes observed in OX1 may reflect redistribution within a global change in elemental composition under specific environmental conditions.

Changes in bulk phytohormone levels do not appear to provide a simple explanation for these transcriptional responses. ABA, JA, SA, and IAA levels were largely unchanged among WT, OX1, and OX2, despite the enrichment of stress-related transcriptional categories (Supplemental Fig. S3). Although some cytokinin species differed between the lines, their contribution to the observed phenotypes remains unclear. Altered hormone sensitivity, tissue-specific hormone distribution, or hormone-independent chloroplast-to-nucleus signaling could nevertheless contribute to the transcriptional remodeling observed in the two lines.

### SMM/SAM metabolism is associated with the distinct physiological state of OX2

One of the most distinctive metabolic features of OX2 was the accumulation of SMM (Fig. 3d). SMM participates in the SMM cycle and represents an important mobile form of reduced sulfur in flowering plants (Bourgis et al., 1999). Manipulation of SMM transport has been shown to affect sulfur and nitrogen metabolism, amino acid transport, plant growth, and seed production (Tan et al., 2010), suggesting that changes in SMM metabolism can have broad physiological consequences. In OX2, sulfur concentration was significantly lower than WT under soil-culture conditions (Fig. S5). The accumulation of SMM in OX2 may therefore reflect altered metabolism and allocation of sulfur, methyl groups, and nitrogen rather than accumulation of an isolated metabolite.

SAM abundance was also higher in OX2 than in OX1 (Fig. 4a). SAM occupies a central position in cellular metabolism, serving as a methyl donor and as a precursor of decarboxylated SAM for polyamine biosynthesis (Watanabe et al., 2021). The difference in SAM abundance was not accompanied by detectable differences in *SAM1* or *SAMDC* transcript levels (Fig. 4b), suggesting that transcriptional regulation of these genes alone cannot explain the different SAM levels. Instead, altered flux through methionine metabolism, the SMM cycle, polyamine biosynthesis, or other SAM-consuming pathways may contribute to the difference between the two lines.

Of particular relevance to the leaf phenotype, SAM also provides the methyl group used by Mg-protoporphyrin IX methyltransferase (CHLM) during chlorophyll biosynthesis (Richter et al., 2016). Consistent with a possible connection between SMM/SAM metabolism and chlorophyll accumulation, exogenous SMM increased Chl *a* content in WT plants (Fig. 4f). Although SMM treatment did not reproduce the enhanced-biomass phenotype of OX2 and instead reduced biomass accumulation (Fig. 4d), this growth response indicates that changes in SMM availability can influence plant growth. Thus, the increased SMM abundance in OX2 may contribute to its altered physiological and growth state, although the relationship between endogenous SMM accumulation and enhanced biomass is likely to be indirect or dependent on the broader metabolic context of OX2.

The mechanism by which SMM affects Chl *a* accumulation remains unclear. SMM could potentially alter flux into methionine and SAM and thereby influence tetrapyrrole metabolism, but changes in sulfur metabolism or indirect signaling mechanisms are also possible. Isotope-tracing experiments using labeled SMM, together with genetic manipulation of SMM-cycle components, will be required to establish whether SMM accumulation is causally connected to chlorophyll metabolism and to determine how it contributes to the distinct metabolic state of OX2.

### Different *RSH3*-overexpression states uncouple photosynthetic performance from biomass accumulation

One of the most intriguing findings of this study is the relationship between photosynthetic performance and biomass. Despite reduced Fv/Fm and Y(II) (Fig. 5), OX1 accumulated more dry biomass than WT, whereas OX2, which maintained near-WT photosynthetic performance, exhibited the greatest biomass accumulation under medium-culture conditions (Fig. 1d, Fig. 5). The presence of 1% sucrose in the growth medium should be considered when interpreting this relationship. Exogenous sucrose may have partially compensated for reduced photosynthetic carbon acquisition in OX1, thereby allowing biomass accumulation despite impaired PSII function. This could also contribute to the absence of significant differences in total carbon content among the genotypes (Supplemental Fig. S4). Analyses under photoautotrophic conditions will therefore be important for determining more directly how altered ppGpp homeostasis affects the relationship between photosynthetic carbon assimilation and growth. This consideration can be partly supported by the fact that the phenotypic variation of photosynthetic performance and biomass between WT and OX1 was consistent under soil-culture conditions in which lower carbon would be supplied to plants than medium-culture conditions.

The phenotype of OX2 is particularly informative in this context. OX2 combined near-WT photosynthetic performance with extensive transcriptional remodeling, a distinct metabolic profile characterized in part by increased SMM/SAM abundance, and enhanced biomass production regardless of the growth conditions. Its increased growth is therefore unlikely to result from a single metabolic change. Rather, OX2 may represent a physiological state in which altered chloroplast signaling and metabolic allocation occur without the substantial loss of photosynthetic function observed in OX1. This possibility is consistent with the broader concept that chloroplast ppGpp functions not simply as an inhibitor of photosynthesis but as a regulator coordinating chloroplast activity with cellular metabolic status.

An important limitation of the present study is that OX1 and OX2 are independent transformants rather than an experimentally calibrated series differing exclusively in ppGpp concentration. Moreover, although ppGpp tended to be elevated in OX2, the increase relative to WT was not statistically significant. Contributions from transgene insertion position, copy number, or other line-specific effects therefore cannot be excluded. Consequently, the present data do not establish a direct dose–response relationship between ppGpp abundance and the observed phenotypes. Multiple independent lines spanning a wider range of ppGpp abundance, or an inducible system allowing ppGpp levels to be manipulated within the same genetic background, will be required to test this relationship directly.

Nevertheless, the contrasting states identified here indicate that perturbation of *RSH3* expression and chloroplast ppGpp homeostasis can be associated with qualitatively different transcriptional, metabolic, and physiological outcomes. Strong *RSH3* expression and high ppGpp accumulation, as represented by OX1, were associated with suppression of photosynthetic function, enhanced photoprotective energy dissipation, and substantial metabolic remodeling. In contrast, OX2 retained photosynthetic performance while exhibiting extensive transcriptional and metabolic changes and enhanced biomass accumulation. These findings raise the possibility that chloroplast ppGpp acts as a regulatory rheostat that coordinates photosynthetic activity, metabolic allocation, and plant growth according to its intracellular abundance. If this relationship can be established using controlled manipulation of ppGpp levels, fine-tuning chloroplast ppGpp homeostasis could provide a strategy for modifying plant metabolism and biomass production without necessarily compromising photosynthetic performance.

## Materials and methods

### Plant materials and growth conditions

*Arabidopsis thaliana* (ecotype Columbia-0) and mutant lines were grown on half-strength MS (1/2 MS) medium solidified with 0.8% (w/v) agar, with or without 1 % (w/v) sucrose, at 23 °C under continuous light (40 µmol photons m^−2^ s^−1^). To generate *RSH3* OX lines, the plasmid construct harboring *RSH3* under the control of the 35S-promoter, as described in Maekawa et al. (2015), was introduced into the *rsh1-rsh2-rsh3* triple mutant (Ono et al., 2021) by a standard Agrobacterium-mediated flower-dip transformation method as described (Maekawa et al., 2015). SMM (WAKO-FujiFilm, Osaka, Japan) was added into the 1/2 MS medium when necessary. For gas change measurement and biomass analysis, we also cultivated Arabidopsis plants in the soil as described in Sakoda et al., 2025. Eight pots were prepared for WT and two *RSH3* OX (OX1 and OX2) lines, respectively. All the plants were watered and fertilized by 5 mM KNO_3_ solution every 3-4 days, while plant arrangements were randomly changed to avoid the spacing effects. Gas exchange measurement was conducted at 59–61 days after sowing, and then shoot was harvested and dried for 72h to evaluate dry weight of above ground biomass. Dried samples were used for the determination of carbon (C), nitrogen (N) and sulfer (S) concentration.

### RNA extraction, RNA sequencing and qRT-PCR

Total RNA was isolated from plants grown on 1/2 MS medium supplemented with 1% (w/v) sucrose under continuous light (40 µmol photons m^−2^ s^−1^) for 14 d using the SV Total RNA Isolation System (Promega, Madison, USA) according to the manufacturer’s instructions. For RNA sequencing, ribosomal RNA was depleted using the riboPool (siTOOLs Biotech, Martinsried, Germany). Libraries were prepared using MGIEasy Fast RNA Library Prep Set (MGI Tech, Shenzhen, China) and sequenced on a DNBSEQ platform (MGI, Sunnyvale, USA) to generate 150-bp paired-end reads. Sequencing reads were mapped to *Arabidopsis thaliana* reference cDNA sequences (Genome assembly TAIR10.1) using STAR (ver. 2.7.9a). Gene-level read counts were obtained using featureCounts (ver. 2.0.3), and expression levels were normalized as transcripts per million (TPM). The data have been deposited with links to BioProject accession number PRJDB45726 in the DDBJ BioProject database.

For qRT-PCR, total RNA was reverse-transcribed using PrimeScript RT reagent Kit (TaKaRa, Kyoto, Japan). The resulting cDNA was diluted fivefold and used as a template for quantitative PCR with TB Green Premix Ex Taq II (TaKaRa, Kyoto, Japan). Thermal cycling conditions followed the manufacturer’s protocol. Relative expression levels were calculated using the [ΔΔCt] method with *ACT2* (AT3G18780) as an internal control.

### Measurement of chlorophyll, ppGpp, metabolite and phytohormone content

Plants were grown on solid 1/2 MS medium, containing 0.8% agar with 1% sucrose, under continuous light (40 µmol photons m^−2^ s^−1^) for 14 days. Chlorophyll (Chl) a and b were extracted with N,N-dimethylformamide at 4℃ for overnight incubation. Then, the the A_663.6_, A_646.6_ were measured using UV-1800 (Shimadzu, Kyoto, Japan), and calculated as described (Porra et al., 1989). ppGpp was extracted and quantified following the procedure reported by Ihara et al. 2015. Metabolite profiling of plant samples was conducted based on the method of Oikawa et al., 2024, and the resulting raw metabolome dataset (Supplemental Table S2) was analyzed by partial least squares-discriminant analysis (PLS-DA) using MetaboAnalyst 6.0 (https://www.metaboanalyst.ca). Phytohormones were extracted, purified, and fractionated following Kojima & Sakakibara, 2012, except that MS-probe modification was omitted. Abscisic acid (ABA), auxins, jasmonic acid (JA), salicylic acid (SA), and cytokinins (CKs) other than their nucleotide forms were analyzed using an ACQUITY Premier HSS T3 column with VanGuard FIT (1.8 µm, 2.1 × 100 mm; Waters), whereas CK nucleotides were analyzed using an Ascentis® Express F5 column (2.7 µm, 3.0 × 150 mm; Merck). LC–MS/MS analyses were performed using an ACQUITY UPLC/Xevo TQ-XS system equipped with an ESI source, and the data were processed using MassLynx™ 4.2 with TargetLynx™ (Waters). For determination of total carbon and nitrogen contents, tissue samples were heated in a microwave oven for 2 min, then dried for 3 h in a drying oven at 80°C. The dry weights of the samples were measured, and elemental analysis (C/N determination) was performed by A-Rabbit-Science Japan Co., Ltd. For soil-grown plants, C, N and S concentration was determined by using a CHNS elemental analyzer (UNICUBE; elementer Japan, Kanagawa, Japan).

### Chl fluorescence and gas exchange measurements

Plants grown on solid 1/2 MS medium, containing 0.8% agar with 1% sucrose under continuous light (40 µmol photons m^−2^ s^−1^) for 15 days were incubated in the dark for 30 min. Then, Chl fluorescence parameters of non-bleached leaves were measured under actinic light (55 μmol photons m^−2^ s^−1^) using the IMAGING-PAM Maxi version Chlorophyll Fluorometer (Walz, Effeltrich, Germany). The maximum quantum yield of photosystem II (PSII; Fv/Fm) was calculated as (Fm − Fo)/Fm. The effective quantum yield of PSII (Y[II]) during steady-state photosynthesis was calculated as (Fm′− Fs)/Fm′. NPQ was calculated as (Fm − Fm′)/Fm′.

Gas exchange measurement was conducted as described in Sakoda et al., 2025, using the whole-plant chamber connected to an open gas exchange measurement system, LI6800 (*LI-COR*, Lincoln, NE, USA). A CO_2_ assimilation rate at the whole plant level (*A*_plant_) was measured under the environmental conditions as follows; a CO_2_ concentration of 400 µmol mol^-1^, air temperature of 26℃, flow rate of 1600 µmol s^-1^. After *A*_plant_ reaches a steady state under a PPFD of 100 µmol m^-2^ s^-1^ (low light), the light intensity was changed to a PPFD of 500 µmol m^-2^ s^-1^ (high light). The *A*_plant_ value was logged at 10 sec intervals for 5 min under low light conditions and subsequent 30 min under high light conditions. A CO_2_ assimilation rate per unit leaf area (*A*) was calculated by dividing the *A*_plant_ by total leaf area.

### Statistical analysis

All experiments were designed and performed with at least three independent replicates. Calculations were performed and graphs and charts were constructed using Microsoft Excel and the *R* software. Statistical differences among the experimental samples were confirmed using Welch’s *t*-test or Tukey test with 95% confidence intervals. Other details such as sample sizes are shown in each legend.

## Declaration of generative AI and AI-assisted technologies in the manuscript preparation process

During the preparation of this work, the authors used ChatGPT (Open AI, GPT-5.5) to assist with improving the English language. The authors reviewed and edited the output as needed and take full responsibility for the content of the published article.

## Acknowledgment

We thank the Integrative Bioscience Facility (Institute of Science Tokyo) for technical assistance.

## Author Contributions

TN and KS performed most of experiments. TN wrote the first draft of the manuscript. YO isolated recombinant plants. KS and SI analyzed data. MK and HS performed phytohormone analysis. AO performed metabolome analysis. SM conceived the study. All authors contributed to interpreting data and writing the manuscript.

## Data Availability Statement

All materials are available from the corresponding author upon request.

## References

1. Aballay, F. E., León Sanchez, I. J., Rodriguez, F. S., Benelli, C., Salaberry, P. J., Scuffi, D., García-Mata, C., Tognacca, R. S., Cecchini, N. M., Field, B., & Petrillo, E. (2026). Alarmone ((p)ppGpp) signalling tunes Arabidopsis thaliana nuclear gene expression to shape the balance of plant immune outcomes. bioRxiv. 10.64898/2026.07.17.739251

2. Bauwe, H., Hagemann, M., & Fernie, A. R. (2010). Photorespiration: Players, partners and origin. Trends in Plant Science, 15(6), 330–336. 10.1016/j.tplants.2010.03.006

3. Blázquez, M. A. (2024). Polyamines: Their Role in Plant Development and Stress. Annual Review of Plant Biology, 75(1), 95–117. 10.1146/annurev-arplant-070623-110056

4. Boniecka, J., Prusińska, J., Dąbrowska, G. B., & Goc, A. (2017). Within and beyond the stringent response-RSH and (p)ppGpp in plants. Planta, 246(5), 817. 10.1007/S00425-017-2780-Y

5. Bourgis, F., Roje, S., Nuccio, M. L., Fisher, D. B., Tarczynski, M. C., Li, C., Herschbach, C., Rennenberg, H., Pimenta, M. J., Shen, T.-L., Gage, D. A., & Hanson, A. D. (1999). S-Methylmethionine Plays a Major Role in Phloem Sulfur Transport and Is Synthesized by a Novel Type of Methyltransferase. The Plant Cell, 11(8), 1485–1497. 10.1105/tpc.11.8.1485

6. Chen, D., Shao, Q., Yin, L., Younis, A., & Zheng, B. (2019). Polyamine Function in Plants: Metabolism, Regulation on Development, and Roles in Abiotic Stress Responses. Frontiers in Plant Science, 9, 1945. 10.3389/FPLS.2018.01945

7. Christopher, J. van R. H., & Ende, W. V. den. (2018). UDP-glucose: A potential signaling molecule in plants? Frontiers in Plant Science, 8, 331100. 10.3389/fpls.2017.02230

8. Crespo, J. L., Menand, B., & Field, B. (2025). Bidirectional regulation between TOR kinase and chloroplasts: Emerging connections in photosynthetic organisms. Journal of Experimental Botany, 00(0), 1–11. 10.1093/JXB/ERAF338

9. Eckardt, N. A. (2015). The Plant Cell Reviews Dynamic Aspects of Plant Hormone Signaling and Crosstalk. The Plant Cell, 27(1), 1. 10.1105/TPC.115.136291

10. Foyer, C. H., & Noctor, G. (2005). Oxidant and antioxidant signalling in plants: A re-evaluation of the concept of oxidative stress in a physiological context. Plant, Cell & Environment, 28(8), 1056–1071.

11. Goto, M., Imamura, S., Takaya, K., & Masuda, S. (2024a). Significance of the plastidial stringent response for plant growth on soil. Plant Growth Regulation, 103(2), 425–437. 10.1007/S10725-023-01109-7/FIGURES/9

12. Goto, M., Nemoto, T., Sakoda, K., Sakurai, A., Imamura, S., & Masuda, S. (2024b). Improved plant biomass production under low nitrogen conditions through conditional accumulation of the second messenger, guanosine tetraphosphate, in chloroplasts and mitochondria. Frontiers in Plant Science, 15, 1524665. 10.3389/fpls.2024.1524665

13. Goto, M., Oikawa, A., & Masuda, S. (2022). Metabolic changes contributing to large biomass production in the Arabidopsis ppGpp-accumulating mutant under nitrogen deficiency. Planta, 255(2), 1–8. 10.1007/s00425-022-03835-0

14. Gray, W. M. (2004). Hormonal Regulation of Plant Growth and Development. PLoS Biology, 2(9), e311. 10.1371/JOURNAL.PBIO.0020311

15. Hikosaka, K., & Terashima, I. (1995). A model of the acclimation of photosynthesis in the leaves of C3 plants to sun and shade with respect to nitrogen use. Plant, Cell & Environment, 18(6), 605–618.

16. Honoki, R., Ono, S., Oikawa, A., Saito, K., & Masuda, S. (2018). Significance of accumulation of the alarmone (p)ppGpp in chloroplasts for controlling photosynthesis and metabolite balance during nitrogen starvation in Arabidopsis. Photosynthesis Research, 135(1–3), 299–308. 10.1007/s11120-017-0402-y

17. Ihara, Y., Ohta, H., & Masuda, S. (2015). A highly sensitive quantification method for the accumulation of alarmone ppGpp in Arabidopsis thaliana using UPLC-ESI-qMS/MS. Journal of Plant Research, 128(3), 511–518. 10.1007/s10265-015-0711-1

18. Joyard, J., Teyssier, E., Miège, C., Berny-Seigneurin, D., Marèchal, E., Block, M. A., Dorne, A. J., Rolland, N., Ajlani, G., & Douce, R. (1998). The Biochemical Machinery of Plastid Envelope Membranes. Plant Physiology, 118(3), 715–723. 10.1104/PP.118.3.715

19. Kojima, M., & Sakakibara, H. (2012). Highly Sensitive High-Throughput Profiling of Six Phytohormones Using MS-Probe Modification and Liquid Chromatography–Tandem Mass Spectrometry. In J. Normanly (Ed.), High-Throughput Phenotyping in Plants: Methods and Protocols (pp. 151–164). Humana Press. 10.1007/978-1-61779-995-2_11

20. Kromdijk, J., Głowacka, K., Leonelli, L., Gabilly, S. T., Iwai, M., Niyogi, K. K., & Long, S. P. (2016). Improving photosynthesis and crop productivity by accelerating recovery from photoprotection. Science, 354(6314), 857–861. 10.1126/science.aai8878

21. Long, S. P., Marshall-Colon, A., & Zhu, X.-G. (2015). Meeting the Global Food Demand of the Future by Engineering Crop Photosynthesis and Yield Potential. Cell, 161(1), 56–66. 10.1016/j.cell.2015.03.019

22. Maekawa, M., Honoki, R., Ihara, Y., Sato, R., Oikawa, A., Kanno, Y., Ohta, H., Seo, M., Saito, K., & Masuda, S. (2015). Impact of the plastidial stringent response in plant growth and stress responses. Nature Plants 2015 1:12, 1(12), 1–7. 10.1038/nplants.2015.167

23. Marco, F., Busó, E., & Carrasco, P. (2014). Overexpression of SAMDC1 gene in Arabidopsis thaliana increases expression of defense-related genes as well as resistance to Pseudomonas syringae and Hyaloperonospora arabidopsidis. Frontiers in Plant Science, 5, 115. 10.3389/fpls.2014.00115

24. Masuda, S., Mizusawa, K., Narisawa, T., Tozawa, Y., Ohta, H., & Takamiya, K. I. (2008). The Bacterial Stringent Response, Conserved in Chloroplasts, Controls Plant Fertilization. Plant and Cell Physiology, 49(2), 135–141. 10.1093/PCP/PCM177

25. Mehrez, M., Romand, S., & Field, B. (2023). New perspectives on the molecular mechanisms of stress signalling by the nucleotide guanosine tetraphosphate (ppGpp), an emerging regulator of photosynthesis in plants and algae. New Phytologist, 237(4), 1086–1099. 10.1111/nph.18604

26. Mizusawa, K., Masuda, S., & Ohta, H. (2008). Expression profiling of four RelA/SpoT-like proteins, homologues of bacterial stringent factors, in Arabidopsis thaliana. Planta, 228(4), 553–562. 10.1007/s00425-008-0758-5

27. Mustroph, A., Zanetti, M. E., Jang, C. J. H., Holtan, H. E., Repetti, P. P., Galbraith, D. W., Girke, T., & Bailey-Serres, J. (2009). Profiling translatomes of discrete cell populations resolves altered cellular priorities during hypoxia in Arabidopsis. Proceedings of the National Academy of Sciences of the United States of America, 106(44), 18843–18848. 10.1073/pnas.0906131106

28. Nemoto, T., Omata, Y., Inazu, M., Sakoda, K., Sakurai, A., Imamura, S., Nonoyama, S., & Masuda, S. (2026). Loss of the plastidial signaling molecule, ppGpp, accumulation alters nuclear gene expression during nitrogen starvation. Frontiers in Plant Science, 17. 10.3389/FPLS.2026.1775338

29. Nomura, Y., Takabayashi, T., Kuroda, H., Yukawa, Y., Sattasuk, K., Akita, M., Nozawa, A., & Tozawa, Y. (2012). ppGpp inhibits peptide elongation cycle of chloroplast translation system in vitro. Plant Molecular Biology, 78(1–2), 185–196. 10.1007/s11103-011-9858-x

30. Oikawa, A., Takeuchi, K., Morita, K., Horibe, Y., Sasaki, R., & Murayama, H. (2024). Effects of Climate Conditions before Harvest Date on Edamame Metabolome. Plants, 13(1). 10.3390/plants13010087

31. Okazaki, Y., & Saito, K. (2011). Recent advances of metabolomics in plant biotechnology. Plant Biotechnology Reports 2011 6:1, 6(1), 1–15. 10.1007/S11816-011-0191-2

32. Ono, S., Suzuki, S., Ito, D., Tagawa, S., Shiina, T., & Masuda, S. (2021). Plastidial (p)ppGpp Synthesis by the Ca2+-Dependent RelA-SpoT Homolog Regulates the Adaptation of Chloroplast Gene Expression to Darkness in Arabidopsis. Plant & Cell Physiology, 61(12), 2077–2086. 10.1093/pcp/pcaa124

33. Pingali, P. L. (2012). Green Revolution: Impacts, limits, and the path ahead. Proceedings of the National Academy of Sciences, 109(31), 12302–12308. 10.1073/pnas.0912953109

34. Porra, R. J., Thompson, W. A., & Kriedemann, P. E. (1989). Determination of accurate extinction coefficients and simultaneous equations for assaying chlorophylls a and b extracted with four different solvents: Verification of the concentration of chlorophyll standards by atomic absorption spectroscopy. Biochimica et Biophysica Acta (BBA) - Bioenergetics, 975(3), 384–394. 10.1016/S0005-2728(89)80347-0

35. Potrykus, K., & Cashel, M. (2008). (p)ppGpp: Still magical? Annual Review of Microbiology, 62(Volume 62, 2008), 35–51. 10.1146/annurev.micro.62.081307.162903

36. Richter, A. S., Wang, P., & Grimm, B. (2016). Arabidopsis Mg-Protoporphyrin IX Methyltransferase Activity and Redox Regulation Depend on Conserved Cysteines. Plant and Cell Physiology, 57(3), 519–527. 10.1093/pcp/pcw007

37. Romand, S., Abdelkefi, H., Lecampion, C., Belaroussi, M., Dussenne, M., Ksas, B., Citerne, S., Caius, J., D’alessandro, S., Fakhfakh, H., Caffarri, S., Havaux, M., & Field, B. (2022). A guanosine tetraphosphate (ppGpp) mediated brake on photosynthesis is required for acclimation to nitrogen limitation in Arabidopsis. eLife, 11, 11:e75041. 10.7554/ELIFE.75041

38. Romand, S., Hu, C., Crepin, A., Nawrocki, W., Lecampion, C., Ksas, B., Citerne, S., Terese, M., Sugliani, M., Caffarri, S., Croce, R., Havaux, M., & Field, B. (2025). Guanosine tetraphosphate (ppGpp) signalling promotes high-light tolerance in Arabidopsis thaliana. *bioRxiv*, 2025.11.06.686924. 10.1101/2025.11.06.686924

39. Rosado-Souza, L., Yokoyama, R., Sonnewald, U., & Fernie, A. R. (2023). Understanding source–sink interactions: Progress in model plants and translational research to crops. Molecular Plant, 16(1), 96–121. 10.1016/j.molp.2022.11.015

40. Sakoda, K., Sakurai, A., & Imamura, S. (2025). Difference in single-leaf and whole-plant photosynthetic response to light under steady and non-steady states in Arabidopsis thaliana. Frontiers in Plant Science, Volume 16-2025. 10.3389/fpls.2025.1532522

41. Sato, M., Takahashi, K., Ochiai, Y., Hosada, T., Ochi, K., & Nabeta, K. (2009). Bacterial Alarmone, Guanosine 5′-Diphosphate 3′-Diphosphate (ppGpp), Predominantly Binds the β′ Subunit of Plastid-Encoded Plastid RNA Polymerase in Chloroplasts. ChemBioChem, 10(7), 1227–1233. 10.1002/CBIC.200800737

42. Sheng, S., Wu, C., Xiang, Y., Pu, W., Duan, S., Huang, P., Cheng, X., Gong, Y., Liang, Y., & Liu, L. (2022). Polyamine: A Potent Ameliorator for Plant Growth Response and Adaption to Abiotic Stresses Particularly the Ammonium Stress Antagonized by Urea. Frontiers in Plant Science, 13, 783597. 10.3389/fpls.2022.783597

43. South, P. F., Cavanagh, A. P., Liu, H. W., & Ort, D. R. (2019). Synthetic glycolate metabolism pathways stimulate crop growth and productivity in the field. Science, 363(6422), eaat9077. 10.1126/science.aat9077

44. Sugliani, M., Abdelkefi, H., Ke, H., Bouveret, E., Robaglia, C., Caffarri, S., & Field, B. (2016). An Ancient Bacterial Signaling Pathway Regulates Chloroplast Function to Influence Growth and Development in Arabidopsis. The Plant Cell, 28(3), 661–679. 10.1105/TPC.16.00045

45. Tal, N., Morehouse, B. R., Millman, A., Stokar-Avihail, A., Avraham, C., Fedorenko, T., Yirmiya, E., Herbst, E., Brandis, A., Mehlman, T., Oppenheimer-Shaanan, Y., Keszei, A. F. A., Shao, S., Amitai, G., Kranzusch, P. J., & Sorek, R. (2021). Cyclic CMP and cyclic UMP mediate bacterial immunity against phages. Cell, 184(23), 5728–5739.e16. 10.1016/j.cell.2021.09.031

46. Tan, Q., Zhang, L., Grant, J., Cooper, P., & Tegeder, M. (2010). Increased Phloem Transport of S-Methylmethionine Positively Affects Sulfur and Nitrogen Metabolism and Seed Development in Pea Plants. Plant Physiology, 154(4), 1886–1896. 10.1104/PP.110.166389

47. Tozawa, Y., Nozawa, A., Kanno, T., Narisawa, T., Masuda, S., Kasai, K., & Nanamiya, H. (2007). Calcium-activated (p)ppGpp synthetase in chloroplasts of land plants. Journal of Biological Chemistry, 282(49), 35536–35545. 10.1074/jbc.M703820200

48. Vanstraelen, M., & Benkov, E. (2012). Hormonal interactions in the regulation of plant development. Annual Review of Cell and Developmental Biology, 28(Volume 28, 2012), 463–487. 10.1146/annurev-cellbio-101011-155741

49. Watanabe, M., Chiba, Y., & Hirai, M. Y. (2021). Metabolism and Regulatory Functions of O-Acetylserine, S-Adenosylmethionine, Homocysteine, and Serine in Plant Development and Environmental Responses. Frontiers in Plant Science, 12, 643403. 10.3389/fpls.2021.643403

50. Werner, A. K., Sparkes, I. A., Romeis, T., & Witte, C. P. (2008). Identification, Biochemical Characterization, and Subcellular Localization of Allantoate Amidohydrolases from Arabidopsis and Soybean. Plant Physiology, 146(2), 323–324. 10.1104/PP.107.110809

51. White, A. C., Rogers, A., Rees, M., & Osborne, C. P. (2016). How can we make plants grow faster? A source–sink perspective on growth rate. Journal of Experimental Botany, 67(1), 31–45. 10.1093/jxb/erv447

52. Yamori, W., Nakazato, I., Qu, Y., Sanga, Y., Miyata, T., Uehara, R., Noto, Y., Namba, K., Fukayama, H., Matsumura, H., & Arimura, S. (2026). Chloroplast genome editing of Rubisco boosts photosynthesis and plant growth. Nature Communications, 17(1), 5066. 10.1038/s41467-026-73783-w

53. Zhu, X.-G., Long, S. P., & Ort, D. R. (2010). Improving photosynthetic efficiency for greater yield. Annual Review of Plant Biology, 61, 235–261. 10.1146/annurev-arplant-042809-112206

